# Motor Unit Firing Patterns and Synergy Structure in Hand Muscles During Single-Finger Isometric Contractions After Stroke

**DOI:** 10.64898/2026.12.28.777079

**Authors:** Zhihao Duan, Paul-Peter Arslan, Jeanette Plantin, Sara Vive, Påvel Lindberg, Ruoli Wang

## Abstract

**Background:** Stroke often leads to persistent impairments in hand function, including reduced finger individuation and impaired coordination among hand muscles. However, most common clinical assessments focus on muscle strength or task performance and often overlook neural coordination at the motor unit (MU) level. Therefore, this study aimed to investigate MU firing behavior and coordination across intrinsic and extrinsic hand muscles during single-finger isometric contractions in individuals with stroke.

**Methods:** High-density surface electromyography signals were recorded from extrinsic and intrinsic hand muscles during single-finger isometric flexion contractions in a visuomotor force-tracking task across all five digits in ten individuals with hemiparesis after stroke and nineteen non-disabled participants. MU spike trains were extracted from the recorded signals to analyze MU firing behavior and coordination across muscles, including MU firing rates, MU synergy, and temporal coupling and coherence between extrinsic and intrinsic MU pools, capturing task-specific activation, intermuscular coordination, and shared neural drive.

**Results:** The results showed that individuals with stroke exhibited impaired hand function and altered MU firing patterns compared with controls. MU firing rates differed between groups during single-finger contractions with individuals with stroke showing (i) reduced firing rates in task-relevant intrinsic muscles, (ii) reduced firing rates in extrinsic muscles across finger tasks, and (iii) increased firing rates in task-irrelevant intrinsic muscles. MU synergy analysis revealed reduced coordination complexity in the stroke group, characterized by fewer synergies explaining variance. Temporal coupling between extrinsic and intrinsic MU pools was similar between the stroke and control groups. MU coherence analysis revealed higher coherence in the stroke group in specific extrinsic-intrinsic MU pool pairings, particularly during the index and middle finger tasks across the delta, alpha, and beta frequency bands.

**Conclusions:** These findings demonstrate altered MU-level neural control after stroke, characterized by less selective firing pattern, reduced synergy complexity, and altered shared neural input across extrinsic and intrinsic hand muscles. This research provides new insights into the neural control mechanisms underlying impaired hand function after stroke and may contribute to improved understanding of motor dysfunction and rehabilitation strategies.

## Introduction

Stroke is one of the leading causes of long-term disability worldwide and frequently results in persistent impairments in upper-limb motor function (1, 2). Among these deficits, impairments in hand movement and finger individuation are particularly common and directly affect the ability to perform daily activities such as grasping, manipulating objects, and other fine motor tasks (3–5). Dexterous hand movements require precise spatial and temporal coordination of multiple extrinsic and intrinsic hand muscles to generate both independent finger movements and coordinated multi-finger actions. This fine motor control is primarily modulated by the motor cortex and corticospinal tract, which regulate the activity of spinal α-motor neurons innervating hand muscles. Motor units (MUs), each comprising of a spinal α-motor neuron and the muscle fibers it innervates, represent the fundamental units that translate neural commands into muscle force (6). Through the coordinated recruitment and firing of MUs within and across hand muscles, the nervous system produces the finely controlled forces required for dexterous hand function (7). Following stroke, damage to cortical motor and descending motor pathways can disrupt these patterns of MU firing pattern and intermuscular coordination, contributing to impaired finger individuation and reduced dexterity. Characterizing how MU-level control of hand muscles is altered after stroke is therefore important for identifying the neural mechanisms underlying impaired finger coordination.

Surface electromyography (EMG), which records the electrical activity generated by muscles, has been widely used to investigate muscle activation and coordination among hand muscles during motor tasks and to characterize their alterations after stroke. For example, Lv et al. reported reduced activation of extrinsic hand muscles during voluntary grasping, tripod pinching, and gripping tasks in the paretic hand compared with the contralateral side following stroke (8). Other studies using EMG recordings have reported excessive co-activation of forearm flexors and extensors during voluntary finger movements in individuals with stroke compared with controls, reflecting reduced selectivity of motor control (9, 10). In addition, EMG-based muscle synergy analyses have shown that stroke survivors exhibit reduced task-dependent modulation of muscle coordination and lower synergy complexity, which has been associated with impaired hand function (11–13). While these studies demonstrated altered muscle activation and impaired coordination during voluntary movements after stroke, conventional EMG reflects the summed electrical activity of multiple MUs and therefore cannot reveal the firing behavior or coordination of individual MUs. Examining MU firing and coordination can therefore provide a more direct characterization of the neural mechanisms underlying muscle activation and coordination.

High-density surface EMG (HD-EMG) combined with advanced decomposition algorithms has enabled the non-invasive identification of individual MU spike trains from surface EMG recordings (14, 15). Using electrode arrays with high spatial resolution, HD-EMG improves the ability to separate overlapping MU action potentials and extract the discharge timings of multiple MUs during voluntary contractions. This technique has been widely used to investigate MU recruitment (16) and firing behavior (17) as well as common neural drive muscles (18). For example, Kizyte et al. reported lower MU recruitment thresholds and reduced firing rates in the tibialis anterior and soleus muscles in individuals with spinal cord injury compared with controls (16). Li et al. found reduced MU firing rates in the paretic first dorsal interosseous (FDI) muscle after stroke (17). In addition, Farina et al. concluded that the effective neural drive to muscles is largely determined by the common synaptic input shared across Mus (18). These advances have enabled the investigation of neural control strategies in both healthy individuals and populations affected by neurological disorders.

Recent studies have investigated the organization of neural inputs to hand muscles at the MU level using HD-EMG decomposition. These organized neural inputs can be characterized as MU synergies, which reflect coordinated activation patterns among groups of MUs across muscles. For example, studies have shown coordinated MU activity across extrinsic and intrinsic hand muscles in healthy individuals during voluntary contractions (19, 20). These findings provide important insights into how groups of MUs are functionally organized to produce coordinated finger forces and hand movements. In addition, several studies have investigated MU firing behavior in individuals with stroke, reporting alterations in MU discharge rates compared with healthy controls. For instance, reduced MU firing rates have been reported in the FDI muscle on the paretic side after stroke, indicating altered neural control of hand muscles (17, 21). Although these studies have provided valuable insights into MU-level alterations in hand muscles, they have primarily focused either on the coordination of MUs across muscles in healthy individuals or on the firing behavior of MUs within individual muscles after stroke. Whether stroke alters the coordinated activity of MUs across multiple hand muscles remains unclear. Moreover, most previous investigations have analyzed a limited number of muscles, and MU coordination across both extrinsic and intrinsic hand muscles during single-finger movements remains largely unexplored. Consequently, it remains poorly understood how MU coordination across intrinsic and extrinsic hand muscles during single-finger contractions is altered in individuals after stroke.

Therefore, this study aimed to investigate MU firing behavior and coordination across intrinsic and extrinsic hand muscles during single-finger isometric contractions in individuals with stroke. Specifically, we examined MU firing patterns across extrinsic and intrinsic hand muscles during different single-finger isometric contractions, together with MU coordination across muscles. By characterizing MU firing patterns across muscles, this study may provide insights into how MU-level neural control is reorganized after stroke. We hypothesize that individuals with chronic stroke adopt less selective MU activation and greater synchronization of MU activity across intrinsic and extrinsic hand muscles during single-finger contractions.

## Methods

### (1) Participants

Ten participants with chronic stroke (eight males; age 49.3 ± 17.0 years; height 175.0 ± 6.6 cm; weight 81.0 ± 23.7 kg; time since stroke 4.5 ± 4.2 years, range: 0.5 - 12.0 years) and nineteen non-disabled control participants (twelve males; age 48.9 ± 11.1 years; height 173.3 ± 9.2 cm; weight 72.8 ± 15.6 kg) were recruited. Detailed characteristics of participants with chronic stroke can be found in Supplementary Table S1. Control participants met the following inclusion criteria: no known neurological disorders and no pain or injuries affecting the forearm or hand within the past six months. Participants with chronic stroke were recruited according to the following criteria: (1) ability to provide written informed consent; (2) ability to communicate with and understand the experimenter’s instructions; (3) at least six months since the first stroke; and (4) persistent reduced movement control in the arm and hand. Before the data collection, all participants received oral and written information about the study and provided written informed consent. The study was approved by the Swedish Ethical Review Authority (registration numbers 2024-02150-02 and 2020-02311). Data collection was conducted at the Promobilia MoveAbility Lab, KTH Royal Institute of Technology (Stockholm, Sweden). A therapist accompanied each participant with stroke throughout the data collection session.

### (2) Experimental protocol and data collection

Participants performed the Box and Block Test (BBT) (22) to assess gross manual dexterity. During the BBT, participants were instructed to transfer as many blocks as possible, one at a time, from one compartment of a box to the other within one minute. The total number of transferred blocks was recorded. Maximal power grip force was measured using a digital hand dynamometer (SAEHAN Corporation, South Korea). These assessments were completed by a subset of participants, including nine participants with stroke (seven males; age 50.4 ± 17.6 years; height 175.1 ± 7.0 cm; weight 81.4 ± 25.1 kg; time since stroke 4.3 ± 4.4 years, range: 0.5 - 12.0 years) and seven non-disabled controls (four males; age 58.1 ± 5.5 years; height 176.9 ± 7.6 cm; weight 77.4 ± 11.7 kg).

All participants completed the following experimental protocol. Participants were seated in a chair with the forearm resting on a table and the wrist maintained in a neutral position. Maximal voluntary isometric flexion contraction force was measured separately for each individual finger using a pinch gauge (B&L Engineering, USA). Two maximal-effort trials were performed for each finger, and the maximal voluntary contraction (MVC) was defined as the highest value obtained across the two maximal efforts. Participants then performed single-finger isometric flexion contractions in a visuomotor force-tracking task, in which each trial consisted of a predefined force trajectory with a 3-second ramp-up phase, a 6-second plateau at approximately 15% of their MVC, and a 3-second ramp-down phase. Three trials were collected for each finger and the order of finger testing was randomized across participants. Finger forces were recorded using a Dextrain Manipulandum device (Dextrain, France). The device is a hand-held system equipped with five pistons connected to individual force sensors, allowing simultaneous measurement of force produced by each finger.

HD-EMG signals were recorded simultaneously from the forearm flexor muscles, forearm extensor muscles, and the dorsal interossei using three 64-channel electrode grids (GR08MM1305; OT Bioelettronica, Italy). Additionally, a 32-channel grid (GR10MM0804; OT Bioelettronica, Italy) was placed over the thenar eminence to record activity from the abductor pollicis brevis (APB) muscle. The overall experimental setup and electrode placement are illustrated below (Fig. 1). HD-EMG signals were acquired in monopolar mode using a multichannel system (Quattrocento, OT Bioelettronica, Italy) at a sampling frequency of 2048 Hz and band-pass filtered between 10 and 500 Hz. Non-disabled participants were assessed with their dominant hand, whereas participants with stroke were assessed with their paretic hand.

**Figure 1.**
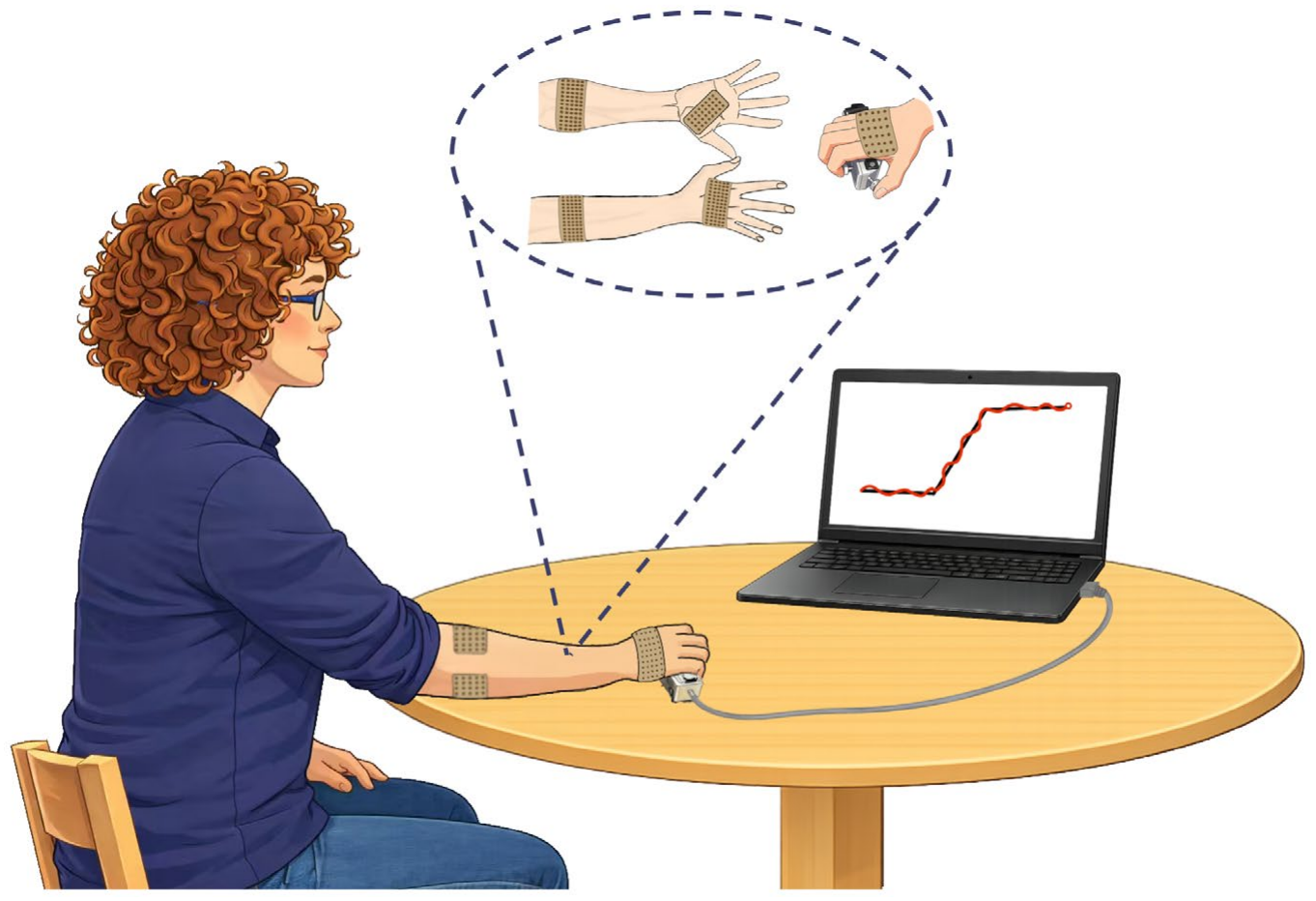
Experimental setup for single-finger isometric contraction task. Participants were seated with the forearm resting on a table and the wrist maintained in a neutral position while holding the Dextrain Manipulandum device. Visual feedback of the target force trajectory (ramp–plateau–ramp profile) was displayed on a laptop screen to guide force production. HD-EMG electrode grids were placed over the forearm flexor muscles, forearm extensor muscles, dorsal interossei, and the abductor pollicis brevis muscle.

### (3) HD-EMG decomposition and MU firing rate analysis

During HD-EMG decomposition, the forearm extensor muscles were treated as a single muscle group, with MUs decomposed jointly across all channels of the corresponding electrode grids. The same approach was applied to the forearm flexor muscles. For the dorsal interossei, the electrode grid was manually subdivided into four anatomical regions corresponding to the FDI, second dorsal interosseous (SDI), third dorsal interosseous (TDI), and fourth dorsal interosseous (QDI) muscles based on their anatomical locations and relative muscle size. Each region was decomposed separately. For the APB muscle, only three rows of the electrode grid were included in the decomposition. Prior to decomposition, the HD-EMG signals were band-pass filtered using a second-order Butterworth filter (20-500 Hz). The filtered signals were then decomposed into individual MU spike trains using a convolutive blind source separation algorithm implemented in DEMUSE software (version 6.0; University of Maribor, Slovenia) (14, 23). All identified MU spike trains were visually inspected and manually refined according to established guidelines (24). Decomposition quality was quantified using the pulse-to-noise ratio (25), and only MUs with a pulse-to-noise ratio greater than 26 dB (26, 27) and more than ten firing events (16) were retained for further analysis. For the MU firing rate analysis, inter-spike intervals shorter than 20 ms or longer than 250 ms (16) were excluded to remove physiologically implausible discharge events. The mean firing rate was then calculated for each muscle during each finger task. For each group, mean firing rates across all muscles and finger tasks were normalized to a 0-1 range using the overall minimum and maximum values from the 5 × 7 task-by-muscle matrix. For visualization, the heatmap color scale was adjusted within each finger-task row to better illustrate the relative firing-rate distribution across muscles.

### (4) MU synergy extraction

To evaluate the dimensionality of MU coordination during single-finger isometric contractions and compare it between control and stroke groups, MU synergy analysis was performed on the MU discharge profiles. MU spike trains were first extracted from an approximately 6-second window surrounding the plateau phase of the contraction. This identical time window was used for the MU synergy, MU pool coupling, and coherence analyses. The extracted spike trains were smoothed by convolution with a 0.4-second Hanning window using zero-phase filtering. The resulting discharge profiles were then Z-scored over the analyzed window to normalize differences across MUs. Normalized MU discharge profiles from both intrinsic and extrinsic muscles were pooled, and synergy analysis was performed only when more than eight MUs were available in the pooled dataset. This threshold was selected empirically to ensure sufficient MU representation for stable factor analysis. The dimensionality of MU coordination was assessed using factor analysis (28), implemented with the *factoran* function in MATLAB R2022b (MathWorks, Natick, MA, USA). The variance accounted for (VAF) was computed as the sum of squared factor loadings across all MUs and factors divided by the total variance of the pooled MU profiles. For each single-finger isometric contraction, the resulting VAF curves as a function of factor number were then computed in both groups.

### (5) MU pool coupling analysis

To quantify temporal coupling between hand extrinsic and intrinsic hand MU pools, cumulative spike trains (CSTs) were constructed separately for forearm flexor, forearm extensor, and intrinsic hand muscles. The intrinsic muscle pool included the APB and the first to fourth dorsal interossei. For each muscle group, binary MU spike trains were summed across all identified MUs to obtain raw CSTs. The raw CSTs were converted into continuous signals by smoothing with a 0.4-second Hanning window using zero-phase filtering and high-pass filtered at 0.75 Hz to remove offsets and slow trends (29). The processed CSTs were extracted over the same predefined time window for the MU synergy analysis. Temporal coupling was quantified separately for flexor–intrinsic and extensor–intrinsic CST pairs. Cross-correlation functions were computed within a ±100 ms lag window, and the maximum absolute correlation coefficient within this window was used as an index of coupling strength.

### (6) MU coherence analysis

To quantify the shared neural input between hand extrinsic and intrinsic MU pools, magnitude-squared coherence was computed separately for flexor-intrinsic and extensor-intrinsic muscle pairs using Welch’s averaged periodogram method with non-overlapping one-second Hanning windows (28). Each MU spike train was extracted from the same predefined time window described above. Only MUs that discharged continuously, without pause exceeding one second within the selected window, were included. Coherence analysis was performed only when both pools contained at least two identified MUs (30). Pooled spike trains were constructed by selecting all possible MU pairs within each pool. For each pair, two MU spike trains were summed to form a CST. Magnitude-squared coherence was then computed between every combination of pooled CSTs from the flexors or extensors and pooled CSTs from the intrinsic muscles. To remove the baseline bias, the mean coherence in the 250-500 Hz frequency range was subtracted from the entire coherence profile (30). The area under the bias-corrected coherence curve, referred to as integrated coherence, was calculated within three frequency bands: delta (0-5 Hz), alpha (6-12 Hz), and beta (15-30 Hz) (28). Integrated coherence values were obtained separately for flexor-intrinsic and extensor-intrinsic pairs and subsequently compared between groups.

### (7) Statistical Analysis

Group differences in BBT and maximum grip force were assessed using multiple linear regression models with group as the main predictor and age, height, and weight as covariates. Similarly, separate linear regression models were used to evaluate group differences in MVC of each finger (thumb, index, middle, ring, and little) using the same covariate structure. MU firing rates were compared using a linear mixed-effects model with group, task, and muscle as fixed effects, and participants and decomposed MUs within each participant as random effects. Post-hoc linear mixed-effects analyses were conducted within each muscle and finger task to examine group differences in firing rate. For the MU synergy analysis, VAF profiles were compared between groups separately for each finger task using a linear mixed-effects model, with VAF as the dependent variable, group and synergy order as fixed effects, and participant and available repetitions within participant as random effects. For temporal coupling between MU pools, group differences were evaluated separately for each finger task and for MU pool pairing (flexor-intrinsic and extensor-intrinsic) using linear mixed-effects models, with group as a fixed effect and participant and available repetitions within participant as random effects. For the integrated coherence results, group differences were assessed separately for each finger task, frequency band (delta, alpha, beta), and MU pool pair (flexor-intrinsic and extensor-intrinsic) using linear mixed-effects models with group as a fixed effect and participant and available repetitions within participant as random effects . All statistical analyses were performed using MATLAB R2022b (MathWorks, Natick, MA, USA). Statistical significance was set at p < 0.05.

## Results

### (1) Finger strength and function

MVC was significantly lower in the stroke group than in the control group for all individual finger tasks (Fig. 2): thumb (stroke vs. control 2.8 ± 1.5 vs 4.8 ± 1.4 kg), index (2.3 ± 1.1 vs 5.4 ± 1.1 kg), middle (2.0 ± 1.0 vs 5.0 ± 1.8 kg), ring (1.8 ± 0.9 vs 3.8 ± 1.0 kg), and little finger (1.4 ± 0.7 vs 3.2 ± 0.8 kg). All group differences remained statistically significant (p < 0.01), after adjusting for age, height, and weight. BBT and maximum grip force assessments were completed by a subset of participants (nine stroke and seven control participants). The stroke group showed significantly reduced gross manual dexterity, with lower BBT scores compared to controls (21.7 ± 15.0 vs 66.7 ± 11.6 blocks, p < 0.01). Maximum grip force was also significantly lower in the stroke group (12.2 ± 11.8 kg) than in controls (37.4 ± 10.1 kg, p < 0.01).

**Figure 2.**
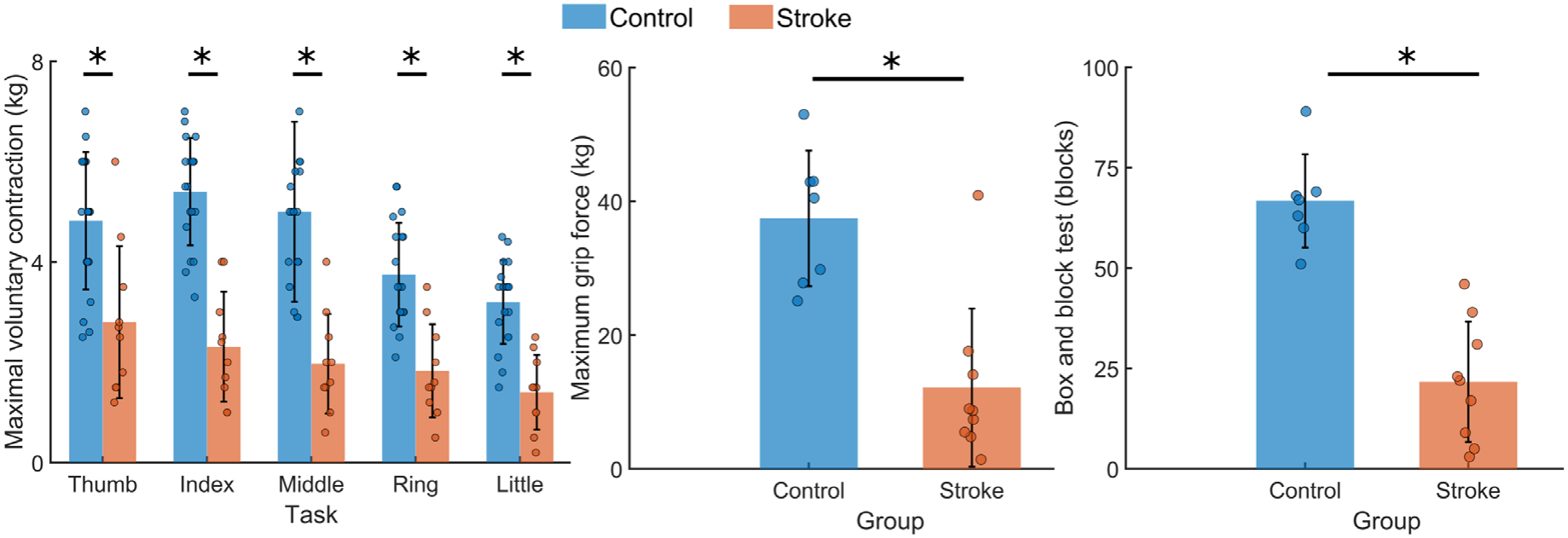
Group comparison of maximal voluntary contraction (MVC), maximum grip force, and Box and Block Test (BBT) performance. Left panel: MVC (kg) during thumb, index, middle, ring, and little finger tasks. Middle panel: maximum grip force (kg). Right panel: BBT performance (number of blocks). Data are shown as mean ± standard deviation with individual participant values overlaid (blue = control, orange = stroke). For the MVC analysis, 19 control and 10 stroke participants were included. For maximum power grip force and BBT, 7 control and 9 stroke participants were included. Statistical significance is indicated by * (p < 0.05).

### (2) MU firing rate

The average number of successfully decomposed MUs per muscle and task is reported in Supplementary Table S2. In the control group, MU firing rates showed clear finger-dependent activation patterns, with task-relevant intrinsic hand muscles having higher firing rates during the corresponding finger movements (Fig. 3). For example, across finger tasks, the FDI showed the highest firing rate during index finger force tracking while the QDI showed highest firing rate during little finger force tracking. In addition, the APB and forearm extensors showed relatively high firing rates across all finger tasks. In contrast, the stroke group showed less selective firing rate distributions, with reduced task-specificity across muscles. Specifically, the FDI showed rather high firing during the ring and little finger tasks while the TDI and QDI showed high firing rate across all finger tasks except the thumb task. Consistent with these differences, the linear mixed-effects model revealed a significant three-way interaction between group, task, and muscle (p < 0.01), indicating differences in MU firing rate between the stroke and control groups varied across finger tasks and muscles.

**Figure 3.**
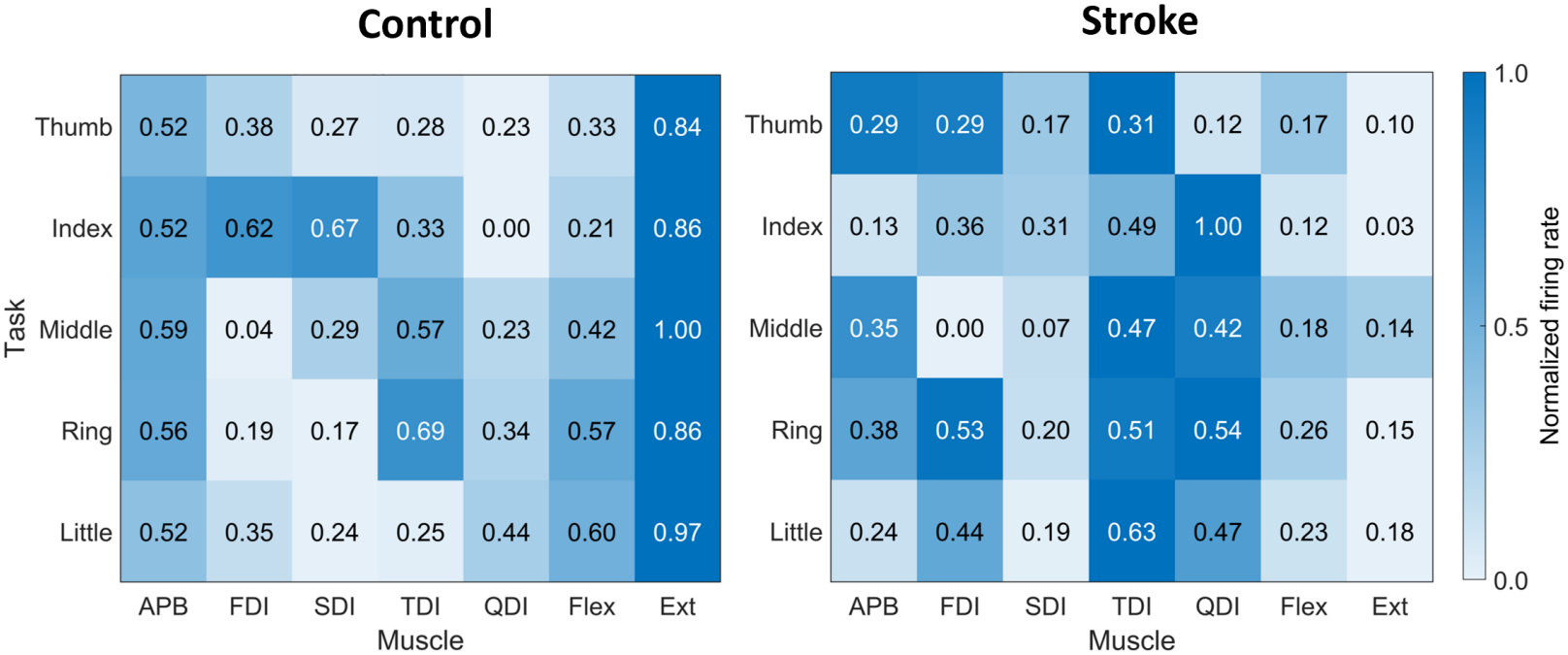
Normalized motor unit firing rate distributions across muscles and finger tasks in the control and stroke groups. Heatmaps values show the normalized mean firing rate for each muscle during thumb, index, middle, ring, and little finger tasks. For each group, mean firing rates were normalized to a 0-1 range across all muscles and tasks, such that 1 indicates the muscle with the highest mean firing rate within that group. Columns correspond to individual muscles, including the thumb abductor pollicis brevis (APB), first dorsal interosseous (FDI), second dorsal interosseous (SDI), third dorsal interosseous (TDI), fourth dorsal interosseous (QDI), forearm flexors (Flex), and forearm extensors (Ext). For visualization, the color scale was normalized within each row to better show the activation pattern across muscles for each finger task, with darker shades indicating higher relative activation.

Post-hoc linear mixed-effects analyses were conducted separately for each muscle and task to further examine group differences in mean MU firing rate (Fig. 4). Detailed MU firing rate values are reported in Supplementary Table S3 with corresponding p-values provided in Supplementary Table S4. During the thumb task, MU firing rates were significantly lower in the stroke group than in controls only for extensor muscle (p < 0.01). During the index task, MU firing rates were significantly lower in the stroke group for the extensor, APB, and FDI muscles, but significantly higher for the QDI (all p < 0.01). During the middle finger task, MU firing rates were significantly lower in the stroke group for the flexor (p < 0.05), extensor (p < 0.01), and SDI (p = 0.02). During the ring finger task, MU firing rates were significantly lower in the stroke group for the extensor muscle (p < 0.01), where the FDI showed higher firing rates in the stroke group ,although the differences were not statistically significant (p = 0.07). During the little finger task, MU firing rates were significantly lower in the stroke group for the flexor (p = 0.04), extensor (p < 0.01), and APB (p = 0.04), with no significant group differences in the other intrinsic hand muscles (all p > 0.05).

**Figure 4.**
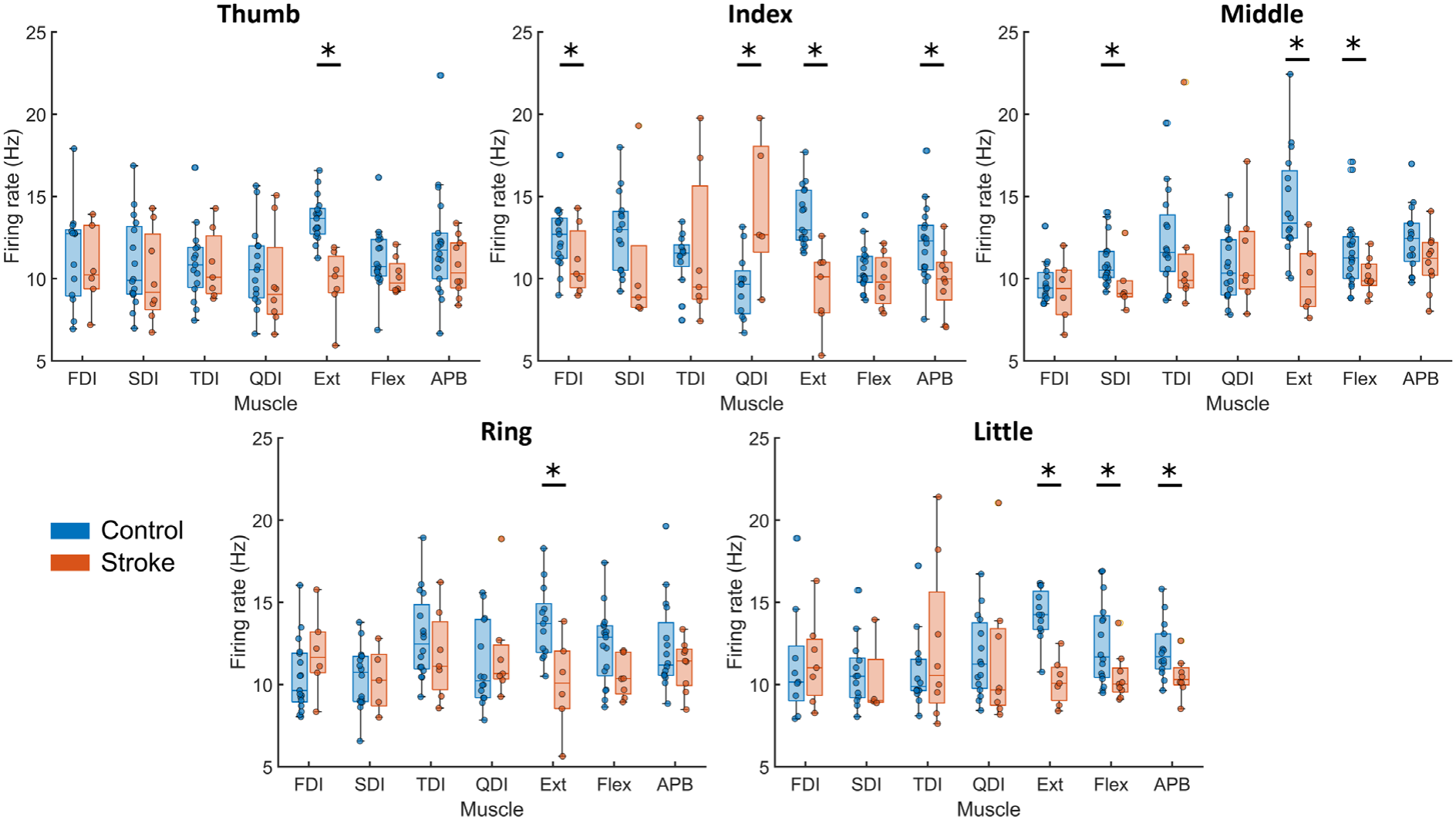
Comparison of motor unit firing rates between control and stroke groups for each recorded muscle during single-finger isometric contractions. Panels correspond to thumb, index, middle, ring, and little finger tasks. Muscles include forearm flexors (Flex), extensors (Ext), thumb abductor pollicis brevis (APB), first dorsal interosseous (FDI), second dorsal interosseous (SDI), third dorsal interosseous (TDI), and fourth dorsal interosseous (QDI). Boxplots show MU firing rate distributions with overlaid participant-level means. Statistical significance is indicated by * (p < 0.05).

### (3) MU synergy

VAF increased progressively with the number of extracted synergies across all finger tasks in both groups (Fig. 5), with detailed values provided in Supplementary Table S5. The first synergy explained the largest proportion of variance in all the tasks, accounting for approximately 34-39% of total variance in controls and 42-48% in the stroke group. For a given number of synergies, VAF was consistently and significantly higher in the stroke group than in controls (Fig. 5) across all finger tasks (all p < 0.01).

**Figure 5.**
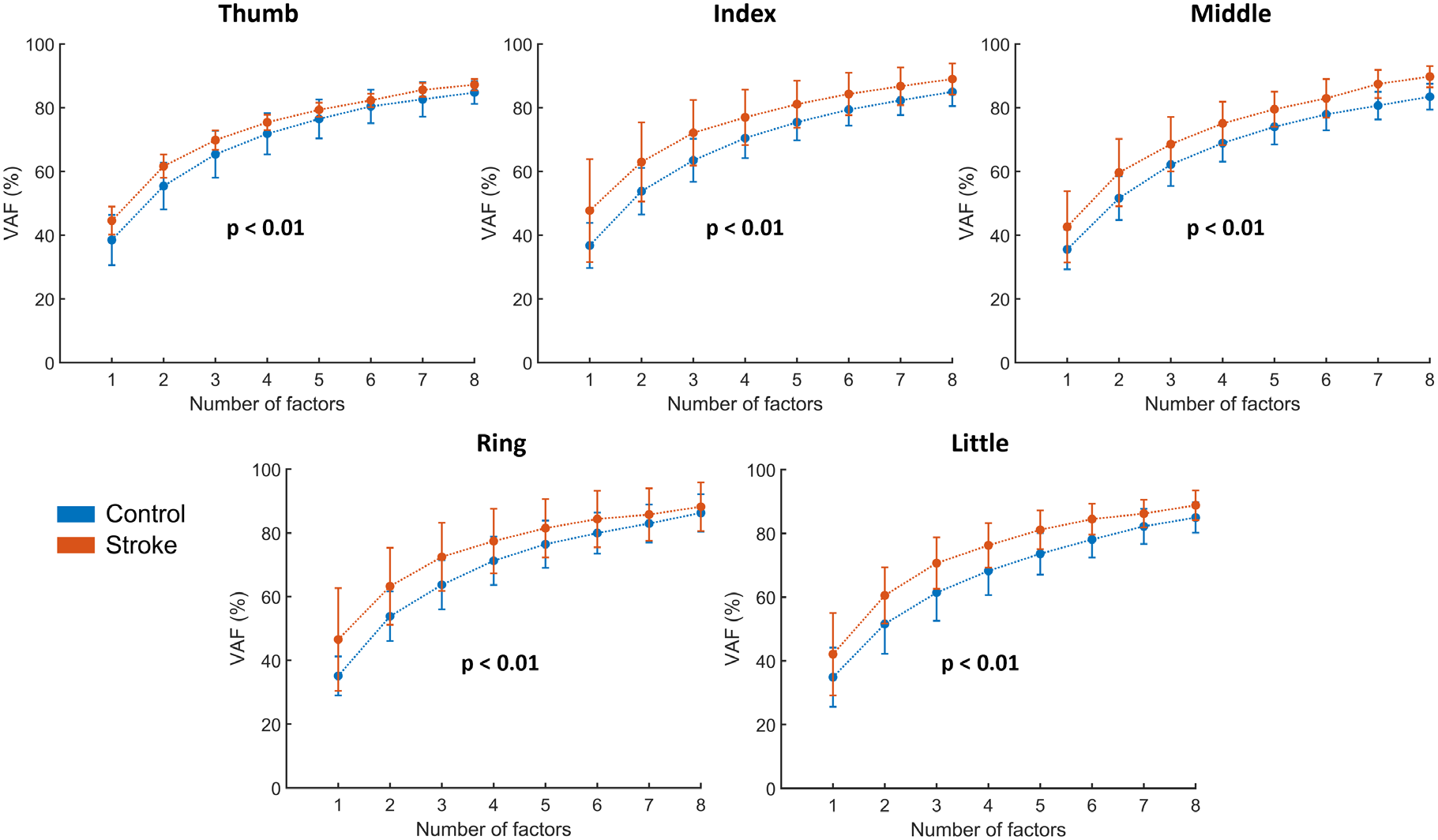
Comparison of variance accounted for (VAF) between control and stroke groups across finger tasks. Mean VAF (%) ± standard deviation is shown as a function of the number of extracted factors (synergy order, 1-8) for the thumb, index, middle, ring, and little finger tasks. Blue and orange curves represent the control and stroke groups, respectively. VAF values were averaged across each participant, and error bars indicate standard deviation. Statistical significance is defined as p < 0.05.

### (4) MU pool coupling

Temporal coupling between extrinsic forearm muscle and intrinsic hand muscle MU pools was quantified using cross-correlation coefficients for flexor-intrinsic and extensor-intrinsic muscle pairs across all finger tasks (Fig. 6), with detailed values provided in Supplementary Table S6. Across tasks, cross-correlation coefficients ranged approximately from 0.6 to 0.75 in both groups. No significant group differences were observed for flexor-intrinsic coupling during the thumb (p = 0.61), index (p = 0.59), middle (p = 0.27), ring (p = 0.86), or little (p = 0.21) finger tasks. Similarly, for extensor–intrinsic coupling did not differ significantly between groups during any finger task, including thumb (p = 0.22), index (p = 0.23), middle (p = 0.48), ring (p = 0.88), and little (p = 0.62).

**Figure 6.**
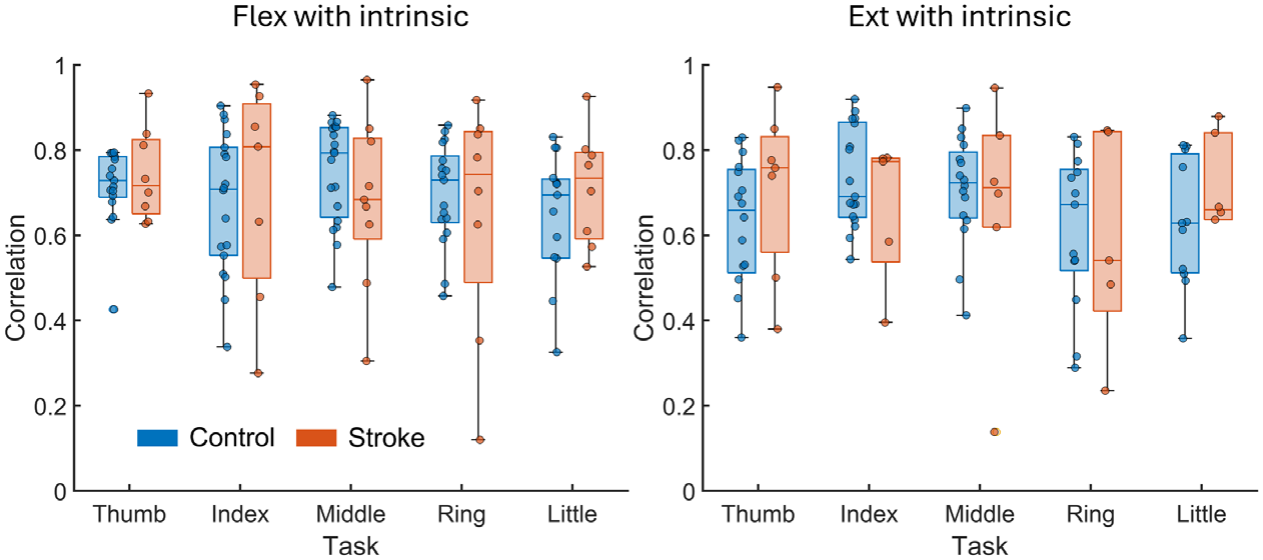
Motor unit pool temporal coupling between forearm and intrinsic hand muscles. Boxplots show the cross-correlation coefficients between flexor (Flex)-intrinsic (left panel) and extensor (Ext)-intrinsic (right panel) motor unit pools during thumb, index, middle, ring, and little finger tasks. Data are presented for control (blue) and stroke (orange) groups.

### (5) MU Coherence

Integrated MU coherence was examined across delta, alpha, and beta frequency bands for flexor-intrinsic and extensor-intrinsic muscle pairs across all finger tasks (Fig. 7), with detailed values provided in Supplementary Table S7. In the delta band, flexor-intrinsic coherence was significantly higher in the stroke group than in controls during the index finger task (p < 0.01), whereas no significant group differences were observed during the other finger tasks (all p > 0.05). Extensor-intrinsic coherence did not differ between groups for any finger task (all p > 0.05). In the alpha band, flexor-intrinsic coherence was significantly higher in the stroke group during the middle-finger task (p = 0.04), with no significant differences during the remaining tasks (all p > 0.05). No group differences were observed for extensor-intrinsic coherence (all p > 0.05). In the beta band, both flexor-intrinsic and extensor-intrinsic coherence were significantly higher in the stroke group during the middle finger task (p = 0.03 and p < 0.01, respectively), while no significant group differences were observed during the other tasks (all p > 0.05).

**Figure 7.**
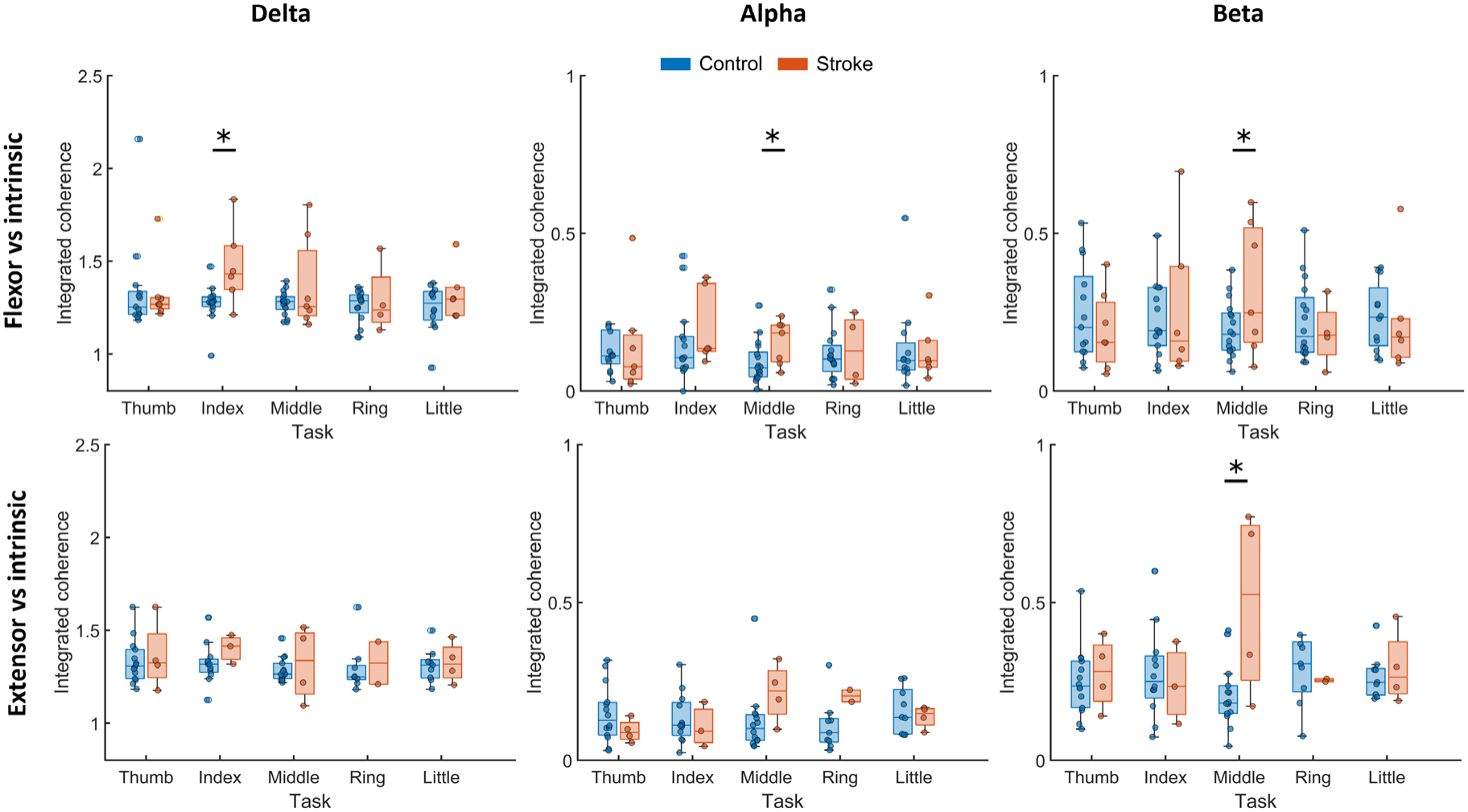
Integrated motor unit coherence across finger tasks in the delta, alpha, and beta frequency bands. Boxplots show participant-level integrated coherence (area under the coherence curve above zero) for the delta (0-5 Hz), alpha (6-12 Hz), and beta (15-30 Hz) bands during thumb, index, middle, ring, and little finger tasks, displayed in separate panels. The upper panels display flexor-intrinsic coherence and the lower panels display extensor-intrinsic coherence. Blue and orange boxes represent the control and stroke groups, respectively. Individual dots indicate participant means after averaging across repetitions. Statistical significance is indicated by * (p < 0.05).

## Discussions

The present study investigated MU-level coordination across intrinsic and extrinsic hand muscles during single-finger isometric contractions in individuals after stroke. Specifically, we examined complementary features of MU firing behavior including firing rate modulation, synergy organization, temporal coupling, and MU coherence between extrinsic and intrinsic muscle groups. Compared with controls, individuals after stroke with impaired hand functions had reduced finger-specificity of MU firing rates and reduced dimensionality of MU synergies. While overall temporal coupling between hand extrinsic and intrinsic MU pools was preserved, MU coherence was increased in certain extrinsic-intrinsic MU pairings across the delta, alpha, and beta frequency bands. These findings indicated altered MU discharge patterns and coordination across hand muscles after stroke, rather than a uniform change across all muscles.

The observed reductions in finger strength and gross manual dexterity confirmed substantial impairments in voluntary force generation and fine motor control in the paretic hand after stroke. Consistent with previous literature, individuals after stroke commonly exhibit deficits in both finger strength and manual dexterity (5, 31–33). The BBT is a reliable and valid measure of gross manual dexterity and is sensitive to stroke-related impairments (22). Lower BBT scores reflect reduced efficiency in grasping, manipulating, and releasing, all of which require coordinated control of finger movement and forces. In the present study, the stroke group also demonstrated approximately 40-60% lower finger strength across tasks, highlighting a significant reduction in voluntary force generation capacity at the individual finger level. Such weakness may reflect reduced voluntary MU activation associated with impaired corticospinal drive, along with secondary changes including muscle atrophy, altered muscle fiber properties, and abnormal co-activation patterns (21, 34, 35). These deficits in voluntary finger strength and gross manual dexterity provide important context for interpreting the MU-level alterations observed in the present study.

MU firing behavior differed between groups in a task- and muscle-specific manner (Figs. 3 and 4), indicating altered modulation of MU firing rather than a uniform reduction in activation. Reduced firing rates were observed in the forearm extensor muscles across several finger tasks, as well as in selected intrinsic hand muscles (APB, FDI, and SDI) and the forearm flexors during specific tasks. These findings align with previous work by Li et al., who reported significantly lower MU firing rates in FDI muscle of the paretic hand during index finger abduction compared with the less-affected side in individuals after stroke (17, 21), and by McNulty et al., who reported lower MU firing rates in upper-limb muscles on the more-affected side than the less-affected side during voluntary contractions (36). Such reductions may reflect diminished descending excitation to the MU pool following stroke, as damage to upper motor neurons and descending pathways can constrain MU discharge rate modulation during voluntary contractions. Impaired MU firing regulation may in turn contribute to the observed weakness and reduced dexterity, given its essential role in force modulation and fine motor control (7). It is noteworthy that consistent reduced firing rates were observed in the forearm extensor muscles during flexion tasks. Although our tasks required finger flexion, extensor activity can contribute to stabilization of the wrist and finger joints. Reduced extensor MU firing may therefore reflect altered antagonist control during task execution, which could compromise joint stabilization and the precision of force production. In contrast to the reduction observed in several muscles, the stroke group also showed increased MU firing rates in non-task-specific intrinsic muscles, including the QDI during the index task and in the FDI during the ring task, although the latter difference was not significant. These patterns may suggest reduced selectivity of neural control after stroke, as reflected by increased co-activation of non-primary muscles and less selective MU activity to task-relevant muscles during individual finger movement. More broadly, controls showed clearer task-dependent firing patterns, with task-relevant intrinsic muscles exhibiting higher firing rates during the corresponding finger task, whereas this differentiation was less distinct in the stroke group. This less selective activation pattern is consistent with previous force-based evidence of reduced finger individuation and increased unintended activation of non-target fingers after stroke (4). These findings suggested that post-stroke alterations in MU firing are characterized not only by reduced firing in selected muscles, but also by a redistribution of MU activity across the hand musculature, resulting in less differentiated muscle activation during individual finger actions.

MU synergy analysis characterizes the dimensional organization of coordinated MU activity. In the present study, the higher VAF observed for a given number of synergies in the stroke group indicated a reduced dimensionality of MU coordination and complexity of hand muscle coordination across hand muscles. This finding is consistent with previous observations of reduced muscle synergy complexity after stroke, where fewer or merged synergies have been reported compared with healthy controls, suggesting reduced flexibility of muscle coordination (12). Similarly, Clark et al. demonstrated that merging of motor modules (i.e., fewer synergies) following stroke was associated with poorer locomotor performance (37). Whereas previous studies have primarily analyzed synergy using conventional surface EMG, the present findings extend these observations to the MU-level, revealing a less differentiated organization of coordinated MUs activity across multiple muscles. The VAF profiles in the control group were comparable to those reported in previous hand MU synergy studies (19, 20). The lower-dimensional organization observed in the stroke group may reflect a reduced capacity to independently modulate different motoneuron pools following damage to descending motor pathways. Consequently, MU activity may become more synchronized and less differentiated, resulting in greater reliance on a common activation pattern across muscles. Such reduced flexibility in MU coordination could constrain fine force modulation during individual finger movements, contributing to reduced manual dexterity.

Despite altered MU firing patterns and synergy organization, temporal coupling between forearm and intrinsic MU pools remained largely preserved after stroke. Previous studies have demonstrated that MUs within the same muscle do not necessarily receive the same synaptic inputs, whereas MUs belonging to different muscles can also share common synaptic input (28, 38). The relatively high correlation coefficients observed across finger tasks in both groups therefore might imply the presence of a shared neural input mechanism between extrinsic and intrinsic MUs. The preservation of temporal coupling may reflect residual descending pathways that continue to provide shared synaptic input to extrinsic and intrinsic MU pools despite impaired corticospinal control. As a result, global coupling between muscle groups may be maintained even when selective, task-specific control modulation required for individual finger control is disrupted.

Integrated MU coherence analysis revealed selective increases in coherence in the stroke group within specific frequency bands and finger tasks. The consistently higher coherence observed in the stroke group across significant comparisons suggests enhanced frequency-specific common input between extrinsic and intrinsic MU pools during selected task conditions. Such enhanced synchronization may reflect a shift toward a more centralized neural control, in which motor output is increasingly governed by a more limited set of common descending inputs to broader MU populations, rather than by a more direct and indirect modulatory pathways (39). Increased coherence may reduce the independence of MU modulation across muscles and thereby limit the flexibility of muscle activation. Previous studies have shown that delta-band coherence is associated with low-frequency common synaptic input involved in force generation (40–42). The higher delta coherence observed in the stroke group may therefore indicate greater reliance on shared low-frequency input during force production, which could also contribute to the increased co-activation of MUs in non-primary muscles. These findings align with the observed reduction in MU synergy dimensionality and altered MU firing behavior, suggesting that post-stroke hand impairment involves a reorganization of both individual MU discharge and the frequency-specific common input shared across muscles, potentially contributing to impaired dexterity and fine motor control.

There were several limitations in this study. The stroke cohort was relatively small, which may limit generalizability and reduce statistical power. The wide range in time since stroke may also increase inter-subject variability, as neural reorganization can differ among participants. All analyses were based on decomposed MUs, which represent only a subset of the total MU pool. Although HD-EMG decomposition provides detailed information on individual MU behavior, the sampled MUs may not fully capture the behavior of the entire MU population. Future advances in decomposition algorithms or integration with computational modeling may allow a more comprehensive characterization of MU pool dynamics. Furthermore, MUs were grouped into functional categories (forearm flexor, extensor, and intrinsic muscles) for coherence and temporal coupling analyses rather than analyzed at the individual muscle level. This was primarily due to anatomical constraints and electrode coverage limitations. Consequently, the analyses reflect synchronization between hand extrinsic and intrinsic MU pools rather than between specific muscles. Future studies employing refined electrode configurations or complementary intramuscular recordings may provide greater muscle specificity. Additionally, the study focused on isometric single-finger contractions, which do not fully represent the complexity of dynamic or functional hand movements in daily activities. Extending these analyses to multi-finger coordination and dynamic movements would enhance the understanding of how MU-level reorganization is related to functional hand performance.

In conclusion, this study showed that individuals with stroke exhibited impaired hand function accompanied by less task-specific MU firing, reduced complexity of MU synergies, and selectively increased MU coherence during single-finger contractions. In contrast, overall temporal coupling between forearm and intrinsic MUs was largely preserved. These findings suggest that post-stroke impairment is characterized not simply by reduced MU activation, but by a reorganization of how neural drive is distributed and shared across hand muscles, resulting in less differentiated and less flexible MU control. By characterizing MU firing behavior, coordination dimensionality, temporal coupling, and frequency-specific shared input across both intrinsic and extrinsic hand muscles, this study provides a new MU-level perspective on the neural reorganization underlying impaired finger individuation after stroke.

## List of abbreviations

APB: Abductor pollicis brevis
BBT: Box and Block Test
CST: Cumulative spike train
EMG: Electromyography
FDI: First dorsal interosseous
HD-EMG: High-density electromyography
MU: Motor unit
MVC: Maximal isometric voluntary contraction
QDI: Fourth dorsal interosseous
SDI: Second dorsal interosseous
TDI: Third dorsal interosseous
VAF: Variance accounted for

## Declarations

### Ethics approval and consent to participate

The study was approved by the Swedish Ethical Review Authority (2020-02311 and 2024-02150-02). All participants signed an informed consent before the experiment.

### Consent for publication

Not applicable.

### Availability of data and materials

Datasets are available upon reasonable request to the corresponding author.

### Authors’ contributions

Z. D. contributed to data collection, data processing and analysis, and drafted the original manuscript. P. A., J. P. and S. V. contributed to data collection. P. L. and R. W. conceptualized the study, contributed to data collection, supervised the project, contributed to the investigation, and participated in drafting the manuscript. All authors have reviewed and approved the final manuscript.

## Acknowledgements

We thank the participants who took part in the experiment. The authors used ChatGPT to assist with language editing and improving the clarity of the manuscript. All scientific content, analysis, and conclusions were developed by the authors.

