## Supplementary Material for "Motor Unit Firing Patterns and Synergy Structure in Hand Muscles During Single-Finger Isometric Contractions After Stroke"

*Table S1. Clinical characteristics of participants with chronic stroke, including age, injury type, time since stroke, time since the last botulinum toxin treatment before data collection, and muscles injected with botulinum toxin. ‘/’ indicates no prior botulinum toxin treatment.*

| ID | Age (years) | Injury type | Time since injury (months) | Time since last botulinum toxin treatment before data collection (months) | Botulinum toxin-injected muscles |
| --- | --- | --- | --- | --- | --- |
| 1 | 39 | Hemorrhage | 77 | 4 | Pronator teres, flexor carpi radialis, flexor digitorum superficialis, flexor digitorum profundus, flexor pollicis longus, flexor pollicis brevis, abductor pollicis. |
| 2 | 49 | Infarction | 11 | / | / |
| 3 | 59 | Infarction | 22 | 2 | Flexor digitorum superficialis, flexor digitorum profundus, flexor pollicis longus |
| 4 | 69 | Infarction | 6 | / | / |
| 5 | 73 | Infarction | 123 | 2 | Biceps brachii, brachioradialis, brachialis, flexor carpi ulnaris, flexor carpi radialis, flexor digitorum superficialis |
| 6 | 67 | Hemorrhage | 86 | 5 | Flexor digitorum superficialis |
| 7 | 34 | Infarction and hemorrhage | 27 | 4 | Flexor carpi radialis, flexor carpi ulnaris, flexor digitorum superficialis, flexor digitorum profundus, flexor pollicis longus, abductor pollicis, opponens pollicis |
| 8 | 44 | Infarction | 40 | / | / |
| 9 | 36 | Hemorrhage | 144 | 3 | Flexor carpi ulnaris, flexor carpi radialis, palmaris longus, third and fourth lumbricals, flexor digitorum superficialis, abductor pollicis |
| 10 | 23 | Hemorrhage | 7 | / | / |

### Results of motor unit firing rate

*Table S2. Average number of decomposed motor units (mean ± SD) for each recorded muscle during single-finger isometric contractions in the control and stroke groups. Values are reported separately for thumb, index, middle, ring, and little finger tasks. Muscles include forearm flexors (Flex), extensors (Ext), thumb abductor pollicis brevis (APB), first dorsal interosseous (FDI), second dorsal interosseous (SDI), third dorsal interosseous (TDI), and fourth dorsal interosseous (QDI).*

| | | Flex | Ext | APB | FDI | SDI | TDI | QDI |
| --- | --- | --- | --- | --- | --- | --- | --- | --- |
| Thumb | Control | 6.1 ± 4.3 | 4.2 ± 2.9 | 2.6 ± 1.5 | 4.5 ± 2.5 | 2.0 ± 1.3 | 1.7 ± 1.2 | 2.8 ± 1.7 |
| | Stroke | 5.6 ± 5.8 | 4.4 ± 3.7 | 3.9 ± 2.6 | 3.5 ± 1.6 | 2.6 ± 1.3 | 2.1 ± 1.5 | 2.4 ± 1.3 |
| Index | Control | 5.8 ± 3.6 | 3.4 ± 2.2 | 2.9 ± 1.5 | 5.0 ± 2.6 | 3.0 ± 2.2 | 2.3 ± 1.5 | 2.1 ± 1.7 |
| | Stroke | 5.4 ± 2.9 | 3.3 ± 2.4 | 3.8 ± 2.5 | 4.4 ± 4.1 | 2.4 ± 1.7 | 1.7 ± 1.1 | 1.8 ± 1.3 |
| Middle | Control | 6.6 ± 4.4 | 3.9 ± 2.4 | 3.9 ± 1.6 | 4.3 ± 2.3 | 4.0 ± 2.3 | 2.3 ± 1.5 | 2.4 ± 1.6 |
| | Stroke | 6.3 ± 5.4 | 3.3 ± 3.3 | 3.1 ± 2.1 | 3.5 ± 2.1 | 3.8 ± 2.0 | 1.9 ± 0.9 | 3.3 ± 1.9 |
| Ring | Control | 7.1 ± 4.5 | 3.2 ± 2.2 | 3.3 ± 1.7 | 3.1 ± 2.2 | 3.1 ± 1.7 | 3.0 ± 1.5 | 2.1 ± 0.7 |
| | Stroke | 5.9 ± 4.6 | 3.2 ± 2.1 | 2.8 ± 2.0 | 6.0 ± 5.8 | 3.6 ± 3.7 | 2.9 ± 2.1 | 3.0 ± 2.2 |
| Little | Control | 5.1 ± 3.8 | 3.1 ± 1.6 | 3.9 ± 1.8 | 3.9 ± 2.2 | 3.2 ± 2.0 | 2.3 ± 1.1 | 2.6 ± 1.3 |
| | Stroke | 5.9 ± 4.9 | 3.9 ± 2.5 | 3.6 ± 1.8 | 2.1 ± 1.8 | 3.8 ± 4.2 | 1.8 ± 1.0 | 3.1 ± 2.5 |

*Table S3. Mean motor unit firing rate (mean ± SD, Hz) across decomposed motor units for each muscle during single-finger isometric contractions in control and stroke groups. Values are reported separately for thumb, index, middle, ring, and little finger tasks. Muscles include forearm flexors (Flex), extensors (Ext), thumb abductor pollicis brevis (APB), first dorsal interosseous (FDI), second dorsal interosseous (SDI), third dorsal interosseous (TDI), and fourth dorsal interosseous (QDI).*

| | | Flex | Ext | APB | FDI | SDI | TDI | QDI |
|---|---|---|---|---|---|---|---|---|
| Thumb | Control | 11.2 ± 1.9 | 13.7 ± 1.4 | 12.1 ± 3.4 | 11.4 ± 3.0 | 10.9 ± 2.7 | 10.9 ± 2.3 | 10.7 ± 2.5 |
| | Stroke | 10.1 ± 1.1 | 9.8 ± 2.0 | 10.7 ± 1.7 | 10.7 ± 2.5 | 10.1 ± 2.8 | 10.8 ± 2.1 | 9.9 ± 3.1 |
| Index | Control | 11.0 ± 1.4 | 13.7 ± 1.8 | 12.1 ± 2.3 | 12.6 ± 2.0 | 12.8 ± 2.5 | 11.2 ± 1.7 | 9.6 ± 2.0 |
| | Stroke | 10.0 ± 1.6 | 9.4 ± 2.5 | 9.9 ± 2.0 | 11.1 ± 2.1 | 10.8 ± 4.8 | 11.7 ± 4.8 | 14.2 ± 4.4 |
| Middle | Control | 11.6 ± 2.2 | 14.4 ± 3.3 | 12.4 ± 2.0 | 9.8 ± 1.3 | 11.0 ± 1.4 | 12.3 ± 2.9 | 10.7 ± 2.0 |
| | Stroke | 10.2 ± 1.1 | 10.0 ± 2.2 | 11.0 ± 1.7 | 9.3 ± 2.0 | 9.6 ± 1.6 | 11.6 ± 4.7 | 11.4 ± 3.1 |
| Ring | Control | 12.3 ± 2.3 | 13.8 ± 2.2 | 12.3 ± 2.8 | 10.5 ± 2.2 | 10.4 ± 1.9 | 12.9 ± 2.6 | 11.2 ± 2.6 |
| | Stroke | 10.6 ± 1.3 | 10.0 ± 2.9 | 11.2 ± 1.5 | 11.9 ± 2.5 | 10.3 ± 1.9 | 11.8 ± 2.7 | 12.0 ± 3.2 |
| Little | Control | 12.5 ± 2.5 | 14.3 ± 1.6 | 12.1 ± 1.7 | 11.3 ± 3.5 | 10.7 ± 2.1 | 10.8 ± 2.3 | 11.7 ± 2.5 |
| | Stroke | 10.5 ± 1.5 | 10.2 ± 1.4 | 10.5 ± 1.2 | 11.4 ± 2.7 | 10.2 ± 2.5 | 12.4 ± 5.0 | 11.6 ± 4.3 |

*Table S4. P-values for group comparisons (control vs. stroke) of mean motor unit (MU) firing rates for each muscle during single-finger isometric contractions. P-values were obtained from linear mixed-effects models fitted separately for each muscle and task, with group as a fixed effect and subject and the number of decomposed MUs for each muscle as random effects. Values are reported separately for thumb, index, middle, ring, and little finger tasks. Muscles include forearm flexors (Flex), extensors (Ext), thumb abductor pollicis brevis (APB), first dorsal interosseous (FDI), second dorsal interosseous (SDI), third dorsal interosseous (TDI), and fourth dorsal interosseous (QDI). Significant group differences are indicated by $p < 0.05$ and highlighted in bold.*

| | Flex | Ext | APB | FDI | SDI | TDI | QDI |
|---|---|---|---|---|---|---|---|
| Thumb | 0.32 | **<0.01** | 0.13 | 0.58 | 0.44 | 0.55 | 0.48 |
| Index | 0.46 | **<0.01** | **<0.01** | **<0.01** | 0.052 | 0.81 | **<0.01** |
| Middle | **<0.05** | **<0.01** | 0.08 | 0.77 | **0.02** | 0.63 | 0.69 |
| Ring | 0.09 | **<0.01** | 0.22 | 0.07 | 0.81 | 0.41 | 0.72 |
| Little | **0.04** | **<0.01** | **0.04** | 0.87 | 0.47 | 0.41 | 0.95 |

### Results of motor unit synergy

*Table S5. Variance accounted for (VAF, %) across synergy numbers for each finger task in control and stroke groups. Values represent mean ± standard deviation of VAF (%) for models including one to eight factors during thumb, index, middle, ring, and little finger tasks. VAF indicates the cumulative proportion of variance explained by the number of synergies.*

| | | 1 | 2 | 3 | 4 | 5 | 6 | 7 | 8 |
|---|---|---|---|---|---|---|---|---|---|
| Thumb | Control | 38.5 ± 7.9 | 55.4 ± 7.4 | 65.4 ± 7.4 | 71.8 ± 6.5 | 76.4 ± 6.1 | 80.4 ± 5.3 | 82.6 ± 5.4 | 84.7 ± 3.6 |
| | Stroke | 44.5 ± 4.4 | 61.6 ± 3.7 | 69.8 ± 3.1 | 75.4 ± 2.4 | 79.3 ± 2.2 | 82.3 ± 2.1 | 85.6 ± 2.2 | 87.2 ± 1.8 |
| Index | Control | 36.7 ± 7.1 | 53.8 ± 7.3 | 63.5 ± 6.8 | 70.4 ± 6.3 | 75.4 ± 5.7 | 79.4 ± 5.0 | 82.3 ± 4.6 | 85.0 ± 4.5 |
| | Stroke | 47.7 ± 16.1 | 63.0 ± 12.4 | 72.1 ± 10.3 | 77.0 ± 8.7 | 81.1 ± 7.4 | 84.3 ± 6.6 | 86.7 ± 5.9 | 89.0 ± 4.9 |
| Middle | Control | 35.5 ± 6.2 | 51.6 ± 6.9 | 62.1 ± 6.7 | 68.9 ± 5.9 | 74.0 ± 5.5 | 77.9 ± 5.0 | 80.7 ± 4.3 | 83.4 ± 4.0 |
| | Stroke | 42.6 ± 11.2 | 59.6 ± 10.6 | 68.5 ± 8.6 | 75.0 ± 6.8 | 79.5 ± 5.5 | 82.9 ± 6.1 | 87.4 ± 4.4 | 89.7 ± 3.3 |
| Ring | Control | 35.1 ± 6.1 | 53.8 ± 7.8 | 63.7 ± 7.7 | 71.2 ± 7.6 | 76.4 ± 7.4 | 79.9 ± 6.4 | 82.9 ± 5.9 | 86.3 ± 5.9 |
| | Stroke | 46.6 ± 16.1 | 63.2 ± 12.1 | 72.5 ± 10.7 | 77.4 ± 10.2 | 81.5 ± 9.2 | 84.4 ± 8.9 | 85.8 ± 8.2 | 88.2 ± 7.6 |
| Little | Control | 34.9 ± 9.3 | 51.6 ± 9.3 | 61.4 ± 8.9 | 68.2 ± 7.6 | 73.6 ± 6.5 | 78.1 ± 5.7 | 82.2 ± 5.5 | 84.9 ± 4.8 |
| | Stroke | 42.0 ± 13.0 | 60.6 ± 8.8 | 70.7 ± 8.1 | 76.2 ± 7.0 | 81.1 ± 6.1 | 84.5 ± 4.9 | 86.2 ± 4.4 | 88.8 ± 4.7 |

### Results of motor unit pool coupling

*Table S6. Motor unit pool coupling (correlation coefficient) between forearm and intrinsic muscle groups during finger tasks. Values represent mean ± standard deviation of the correlation coefficient for flexor–intrinsic and extensor–intrinsic muscle pairs during thumb, index, middle, ring, and little finger tasks.*

| | | Thumb | Index | Middle | Ring | Little |
|---|---|---|---|---|---|---|
| | Control | 0.71 ± 0.09 | 0.68 ± 0.17 | 0.68 ± 0.17 | 0.70 ± 0.12 | 0.61 ± 0.22 |
| Flex vs intrinsic | Stroke | 0.74 ± 0.11 | 0.70 ± 0.26 | 0.68 ± 0.20 | 0.65 ± 0.28 | 0.71 ± 0.13 |
| | p-value | 0.61 | 0.59 | 0.27 | 0.86 | 0.21 |
| | Control | 0.60 ± 0.22 | 0.74 ± 0.12 | 0.71 ± 0.13 | 0.61 ± 0.18 | 0.63 ± 0.15 |
| Ext vs intrinsic | Stroke | 0.71 ± 0.20 | 0.66 ± 0.17 | 0.66 ± 0.28 | 0.59 ± 0.26 | 0.56 ± 0.44 |
| | p-value | 0.22 | 0.23 | 0.48 | 0.88 | 0.62 |

### Results of motor unit coherence

*Table S7. Integrated motor unit coherence across frequency bands and finger tasks in control and stroke groups. Values represent mean ± standard deviation of integrated coherence for flexor–intrinsic and extensor–intrinsic muscle pairs within the delta (0-5 Hz), alpha (6-12 Hz), and beta (15-30 Hz) frequency bands during thumb, index, middle, ring, and little finger tasks. Integrated coherence was calculated as the area under the bias-corrected coherence curve above zero.*

| | | | Thumb | Index | Middle | Ring | Little |
|---|---|---|---|---|---|---|---|
| Flex vs intrinsic | | Control | 1.35 ± 0.26 | 1.27 ± 0.10 | 1.27 ± 0.06 | 1.26 ± 0.09 | 1.25 ± 0.13 |
| | Delta | Stroke | 1.33 ± 0.18 | 1.47 ± 0.21 | 1.37 ± 0.25 | 1.29 ± 0.19 | 1.33 ± 0.14 |
| | | p-value | 0.92 | **<0.01** | 0.13 | 0.58 | 0.29 |
| | | Control | 0.19 ± 0.25 | 0.15 ± 0.12 | 0.09 ± 0.07 | 0.12 ± 0.08 | 0.14 ± 0.14 |
| | Alpha | Stroke | 0.14 ± 0.16 | 0.20 ± 0.12 | 0.16 ± 0.07 | 0.13 ± 0.11 | 0.13 ± 0.09 |
| | | p-value | 0.70 | 0.42 | **0.04** | 0.75 | 0.92 |
| | | Control | 0.25 ± 0.15 | 0.23 ± 0.12 | 0.19 ± 0.09 | 0.22 ± 0.12 | 0.24 ± 0.11 |
| | Beta | Stroke | 0.19 ± 0.12 | 0.26 ± 0.24 | 0.32 ± 0.21 | 0.18 ± 0.10 | 0.22 ± 0.18 |
| | | p-value | 0.46 | 0.53 | **0.03** | 0.59 | 0.91 |
| Ext vs intrinsic | | Control | 1.33 ± 0.12 | 1.32 ± 0.11 | 1.29 ± 0.07 | 1.29 ± 0.13 | 1.31 ± 0.09 |
| | Delta | Stroke | 1.36 ± 0.19 | 1.40 ± 0.08 | 1.32 ± 0.20 | 1.32 ± 0.16 | 1.33 ± 0.11 |
| | | p-value | 0.75 | 0.29 | 0.51 | 0.56 | 0.58 |
| | | Control | 0.15 ± 0.09 | 0.13 ± 0.08 | 0.12 ± 0.10 | 0.11 ± 0.08 | 0.16 ± 0.07 |
| | Alpha | Stroke | 0.09 ± 0.04 | 0.11 ± 0.07 | 0.21 ± 0.09 | 0.20 ± 0.03 | 0.14 ± 0.04 |
| | | p-value | 0.18 | 0.77 | 0.13 | 0.22 | 0.59 |
| | | Control | 0.25 ± 0.11 | 0.28 ± 0.14 | 0.21 ± 0.10 | 0.36 ± 0.26 | 0.27 ± 0.07 |
| | Beta | Stroke | 0.28 ± 0.11 | 0.24 ± 0.13 | 0.50 ± 0.29 | 0.25 ± 0.01 | 0.22 ± 0.18 |
| | | p-value | 0.70 | 0.90 | **<0.01** | 0.60 | 0.58 |
